# Site-specific TMS-evoked EEG responses across the face, hand, and leg areas of the primary motor cortex

**DOI:** 10.64898/2026.12.08.772405

**Authors:** Negar Namdar, Jukka Saari, Laura Säisänen, Sara Määttä, Jelena Hyppönen, Päivi Koskenkorva, Elisa Kallioniemi

## Abstract

The primary motor cortex (M1) is organized somatotopically and is a common target for neuromodulation therapies. Because somatotopic representations within M1 differ physiologically, their responses to stimulation likely differ as well. We delivered 150 single transcranial magnetic stimulation (TMS) pulses at 90% of the site-specific resting motor threshold (rMT) to the face, hand, and leg representations of the left M1 in 18 healthy participants while recording electroencephalography (EEG), and compared rMT, TMS-evoked potentials (TEPs), global field power (GFP), event-related spectral perturbation (ERSP), and inter-trial coherence (ITC). rMT was lowest for hand and higher for leg and face. TEPs differed between stimulation sites. Within the first ∼80 ms, face stimulation evoked a bilateral complex (ipsilateral N21, contralateral N27), and leg stimulation evoked a larger P30 than hand stimulation and a distinct N45 at the ipsilateral M1, absent after face and hand stimulation. In the N100 window, the negativity was centered on the vertex after leg stimulation and over left centro-parietal electrodes after hand stimulation, whereas face stimulation evoked a later negativity (N154) over the left lateral scalp near the stimulation site. GFP was largest after face stimulation. ERSP and ITC followed the same site-specific pattern: face responses dominated early at the ipsilateral M1, and leg and hand differed longest at the vertex. Stimulation intensity alone did not explain these differences. TMS-EEG responses from the hand representation therefore cannot be generalized to other M1 representations, which should be considered when TMS targets other regions of the motor homunculus.

## Introduction

The primary motor cortex (M1) is crucial for initiating and controlling voluntary movements and plays a key role in motor learning, motor adaptation, and sensory integration (Penfield and Rasmussen 1950; Yokoi et al. 2018; Cousineau et al. 2022). M1 is functionally organized and follows a somatotopic arrangement, wherein different body parts are represented sequentially from medial to lateral: the leg is represented medially near the interhemispheric fissure, the hand on the lateral convexity, at the so-called hand knob structure (Boroojerdi et al. 1999), and the face most laterally (Penfield and Rasmussen 1950). Through its extensive connections to the primary somatosensory cortex, premotor and supplementary motor areas, posterior parietal cortex, basal ganglia, cerebellum, thalamus, and anterior cingulate cortex, M1 has become a common target for neuromodulation and neurorehabilitation approaches, as well as studies investigating motor control, pain mechanisms, and sensorimotor integration (Penhune and Doyon 2005; Arai et al. 2012; Ayache et al. 2016; Khrulev et al. 2022; Ranieri et al. 2022; Munakomi et al. 2026).

A critical factor in both basic and clinical applications targeting M1 is cortical excitability, the readiness of cortical neurons to generate activity in response to stimulation. Understanding regional excitability profiles is essential for localizing function and specialization, uncovering mechanisms underlying neuropsychiatric disorders, guiding targeted therapies, and advancing neuromodulation techniques (Lefaucheur and Picht 2016; Zhang et al. 2025; Ziemann et al. 2026). Despite the somatotopic organization of M1 and documented physiological differences between body representations, such as cell and neuronal densities (Young et al. 2013), most research has focused exclusively on the M1-hand area, with findings often generalized to other M1 regions without validation. Limited research has systematically examined the excitability profiles of M1-face (Weiss Lucas et al. 2019) and M1-leg (Kirchhoff et al. 2026) areas, and a recent direct comparison included the hand, arm, and leg but not the face representation (Nazarova et al. 2026), leaving a critical gap in our understanding of M1 organization.

Transcranial magnetic stimulation (TMS) is a non-invasive neuromodulation technique that uses time-varying magnetic fields to induce electrical currents in the underlying cortical tissue, leading to transient neuronal depolarization (Barker et al. 1985). When applied to M1 using sufficiently high stimulation intensities, TMS elicits measurable responses in both peripheral musculature and the cortex itself, offering a unique window into motor system excitability and functional architecture (Rossini et al. 2015; Ziemann et al. 2026). The corticospinal effects of TMS can be quantified through electromyographic recordings of motor-evoked potentials (MEPs), which are short-latency muscle responses that serve as a well-established biomarker of corticospinal excitability (Rothwell et al. 1991). TMS combined with electromyography (EMG), known as TMS-EMG, enables direct measurement of these responses, providing insight into the functional integrity and plasticity of descending motor pathways (Rothwell et al. 1991; Rossini et al. 2015). Although MEPs recorded from hand muscles have been widely used to map cortical representations of individual fingers (Wilson et al. 1993; Danner et al. 2008; Pitkänen et al. 2015; Kallioniemi and Julkunen 2016; Kallioniemi et al. 2016; Reijonen et al. 2020), this approach alone cannot capture cortical dynamics within M1 itself. Because the MEP reflects the summed output of the entire corticospinal pathway, including spinal motoneuron and muscle excitability, it provides only an indirect index of cortical activity, and changes in MEP amplitude can arise from spinal rather than cortical sources (Rossini et al. 2015).

In contrast to EMG, combining TMS with electroencephalography (EEG), known as TMS-EEG, allows assessment of both local and distributed cortical responses, making it especially valuable for studying motor areas with complex connectivity patterns or limited peripheral accessibility. TMS-EEG captures TMS-evoked potentials (TEPs), transient voltage deflections that reflect the timing, magnitude, and propagation of neural activity from the stimulation site to connected brain regions through sequential stages of cortical activation (Hernandez-Pavon et al. 2023). Key TEP components of M1-hand are early N15, P30, N45, P60, occurring within the first ∼80 ms, and the late N100 and P180, which are thought to index distinct neurotransmitter processes (Farzan and Bortoletto 2022). The P30 and P180 have been proposed as markers of cortical activity mediated, at least in part, by voltage-gated sodium channels (VGSCs) (Cash et al. 2017; Darmani et al. 2018; Belardinelli et al. 2021). The N45 has been associated with the interaction between GABA_A_-ergic inhibitory and NMDA-mediated excitatory neurotransmission, whereas the P60 is thought to index the balance between AMPA-mediated excitation and GABA_A_-ergic inhibition. Increased inhibitory tone and/or reduced excitatory drive have been linked to enhanced N45 amplitudes and attenuated P60 responses, respectively (Premoli et al. 2014; Rogasch et al. 2015; Gordon et al. 2023b). The morphology and timing of TEPs are sensitive to stimulation parameters and anatomical variability, including cortical folding and neuronal orientation (Ilmoniemi et al. 1999; Komssi et al. 2004; Guidali et al. 2023; Beck et al. 2024). Studies targeting the M1-hand area have shown that TMS-induced activity propagates to contralateral M1, premotor, sensory, and prefrontal regions (Komssi et al. 2002; Rogasch et al. 2013a; Määttä et al. 2017; Saari et al. 2018). It has also been shown that trials that elicit MEPs in the contralateral hand are associated with stronger functional connectivity, especially between M1 and somatosensory areas (Petrichella et al. 2017). However, TEP characteristics in M1-face and M1-leg remain poorly characterized, despite evidence that these subregions differ in neuronal density, inhibitory circuitry, and anatomical accessibility (Young et al. 2013). For M1-leg, the immediate and early TEPs were characterized only recently (Beck et al. 2026).

Although M1 somatotopy is not strictly modular, with distributed and overlapping networks within each subdivision (Kakei et al. 1999; Sanes and Donoghue 2000; Gordon et al. 2023a; Lemon and Morecraft 2023; Deo et al. 2026), the major effector representations remain spatially and functionally distinct at the centimeter scale resolved by TMS. This coarse-scale separability is what makes a regional comparison of face, hand, and leg tractable, even though their representations intermix at finer scales. Furthermore, the cortical area devoted to each body part is not proportional to its physical size but instead reflects the complexity and precision of motor control required by different body parts.

Regions such as the hand and tongue, which direct fine motor control, occupy disproportionately large cortical areas compared to regions governing gross motor functions such as the leg and trunk (Penfield and Boldrey 1937; Penfield and Rasmussen 1950). Each M1 subregion also encodes distinct aspects of movement: some areas specialize in initiating broad postural adjustments, while others execute highly refined, goal-directed movements (Rizzolatti et al. 1988; Graziano et al. 2002).

These functional specializations are supported by underlying anatomical and physiological differences. Fine motor control regions within M1, such as those for the hand and face, possess specialized microcircuitry with greater synaptic complexity and inhibitory modulation compared to regions controlling proximal or axial muscles (Young et al. 2013). Additionally, M1 subregions are connected to distinct descending pathways: the corticospinal tract innervates spinal motor neurons to control limb and trunk movements, while the corticobulbar tract projects to brainstem cranial nerve motor neurons responsible for facial movements and speech (AbuHasan and Munakomi 2023). Together, these organizational, microstructural, and connectional differences provide a strong anatomical basis for expecting regional variation in cortical excitability across M1 somatotopic representations.

A systematic comparison of TEPs across these regions is essential to determine whether excitability and inhibition exhibit uniform properties across M1 or whether the face, hand, and leg representations follow different cortical dynamics. However, the effectiveness of TMS in eliciting cortical responses depends on several biophysical and anatomical factors, including pyramidal neuron orientation relative to the induced electric field, current direction and strength, and target proximity to the scalp surface (Ilmoniemi et al. 1999). Due to the rapid spatial decay of the magnetic field, the TMS-induced electric field effectively reaches only 1–1.5 cm into the cortex (Deng et al. 2013), with a spatial resolution of approximately 0.5–1 cm (Sliwinska et al. 2014). This limitation poses distinct challenges for the application of TMS-EEG to different M1 subregions: the leg area is located deep within the interhemispheric fissure, while the face area is embedded within cortical folds near the Sylvian fissure (Luppino and Rizzolatti 2000). Moreover, subtle shifts in coil position can result in unintended stimulation of adjacent representations, particularly in densely packed somatotopic zones where cortical sites for wrist and finger extension are separated by only a few millimeters (Roux et al. 2020). These anatomical constraints (limited depth penetration, complex folding patterns, and the need for millimeter-precision targeting) make leg and face substantially harder to target than hand. This targeting difficulty, together with the ease of recording MEPs from hand muscles, has likely contributed to the overrepresentation of the more accessible hand area in TMS literature, while leg and face remain understudied.

Given the anatomical, microstructural, and connectional differences across M1 somatotopic regions described above, we hypothesized that cortical excitability would differ significantly between face, hand, and leg representations. We investigated these differences using combined TMS-EMG and TMS-EEG in healthy participants. First, we assessed corticospinal excitability by measuring resting motor threshold (rMT) for each region. Second, we examined cortical excitability through TEPs, analyzing the waveforms and topographies of the early (P30, N45, P60) and late (N100, P180) components. Third, we evaluated the spatial distribution and propagation of TMS-evoked activity by comparing TEP topographies and global field power (GFP) across regions. Finally, we analyzed time-frequency characteristics using event-related spectral perturbations (ERSP) and inter-trial coherence (ITC) to identify region-specific patterns of oscillatory power and phase synchronization. We predicted that these measures would reveal distinct excitability profiles for each somatotopic region, reflecting their unique neurophysiological properties.

## Materials and Methods

### Subjects

Eighteen healthy right-handed volunteers (11 females, 7 males; age range: 23–72 years, mean age: 46.5 ± 17.3 years) participated in the study. The exclusion criteria were a diagnosis of neurological or psychiatric disorder, use of pharmaceuticals affecting the central nervous system, any abnormalities in the nerves or muscles, and typical contraindications to TMS and magnetic resonance imaging (MRI) (Rossini et al. 2015; Rossi et al. 2021). All participants provided written informed consent after receiving a detailed description of the study protocol. The study was conducted in accordance with the Declaration of Helsinki and approved by the local ethics committee (protocol number: 267/2017).

### Recordings

#### A. Magnetic resonance imaging

Structural T1- and T2-weighted MR images were acquired for each participant using a 3T MRI scanner (Philips Achieva 3.0 TX; Philips, Eindhoven, The Netherlands) before the TMS experiment. A neuroradiologist screened all images to exclude participants with incidental findings or structural abnormalities. None were found, and thus, none of the participants were excluded. The T1-weighted images were used for neuronavigation during TMS.

#### B. Transcranial magnetic stimulation

An eXimia TMS stimulator (version 3.2.2; Nexstim Plc., Helsinki, Finland) with a figure-of-eight coil and biphasic stimulation waveform was used to deliver TMS pulses. This navigated TMS system provides real-time visualization of the coil position relative to individual cortical anatomy and estimates the induced electric field strength at the target location. During stimulation, muscle activity was monitored and recorded via TMS-locked EMG using an integrated eXimia EMG device. Disposable Ag/AgCl surface electrodes were placed in belly-tendon montage over the right first dorsal interosseous (FDI), as well as the tibialis anterior muscle of the right leg and the mentalis muscle on the right chin.

#### C. Electroencephalography

EEG was recorded using a TMS-compatible 64-channel amplifier (BrainVision Recorder version 1.20; Brain Products GmbH, Gilching, Germany). Sixty-one Ag/AgCl scalp electrodes were positioned according to the international 10-10 system. Ground and reference electrodes were placed on the forehead. Electrode-to-skin impedances were maintained below 5 kΩ throughout the experiment. The EEG signal was sampled at 5 kHz with a 0–1000 Hz bandpass filter. To minimize auditory evoked potentials from the TMS coil click, participants wore foam earplugs and listened to continuous white noise delivered through TMS-compatible earphones, with volume adjusted individually to mask the coil sound while maintaining comfort (ter Braack et al. 2015; Hernandez-Pavon et al. 2023)

### TMS-EMG and TMS-EEG experiment

The experimental session began with motor mapping to identify the optimal stimulation site for each target region. The three somatotopic regions (face, hand, and leg) were assessed in a randomized order across participants to control for potential order and fatigue effects. For each region, the cortical representation of the corresponding target muscle (right FDI for hand, right tibialis anterior for leg, and right mentalis for face) was mapped by systematically varying coil location and orientation over the left M1 until the site eliciting the largest MEPs was identified (the hotspot). At this hotspot, rMT was determined using the TMS Motor Threshold Assessment Tool 2.0 (Awiszus 2003), which defines rMT as the minimum intensity required to elicit MEPs with no preceding muscle activity in the 50 ms pre-stimulus baseline period ≥ 50 µV in tibialis anterior and FDI and ≥ 30 µV in mentalis in at least 50 % of trials, the lower criterion reflecting the smaller motor responses typically recorded from facial muscles (Säisänen et al. 2015). A train of 150 single TMS pulses was then delivered to the hotspot at 90% rMT, with a randomized inter-trial interval of 2.5–3.5 s to minimize anticipation and cortical adaptation. Subthreshold stimulation evokes clear early TEPs over the hand, arm and leg representations of M1 (Nazarova et al. 2026). The experiment lasted approximately 4 hours and the majority of them were conducted in the evening.

### Data analysis

EEG analysis was carried out in MATLAB (R2015b; MathWorks, Natick, MA, USA) using EEGLAB (Delorme and Makeig 2004), with preprocessing based on previously published TMS-EEG pipelines (Korhonen et al. 2011; Rogasch et al. 2014; Saari et al. 2018) and dedicated toolboxes (Atluri et al. 2016; Rogasch et al. 2017). Preprocessing began by attenuating low-frequency drift in the raw data using a 4-s median filter. To suppress the largest component of the immediate TMS-pulse artifact, samples from 0 to 10 ms post-pulse were zero-padded. Channels with poor contact or persistent artifacts were then identified and removed. The continuous data were segmented into epochs spanning −1000 to 1000 ms relative to each pulse and baseline-corrected to the interval from −1000 to 0 ms. Epochs containing large non-TMS artifacts (e.g., movement or muscle activity) were then rejected.

A two-stage independent component analysis (ICA) approach (Hyvärinen and Oja 2000) was central to the pipeline. The first ICA was computed on the epoched data, and the resulting weights were applied to the continuous data to avoid edge artifacts during subsequent filtering. After the components capturing the high-amplitude TMS-induced artifact were removed, the 0 to 15 ms post-pulse interval was linearly interpolated. The data were then downsampled to 1 kHz and filtered with a 1–80 Hz bandpass filter and a 50 Hz notch filter. A second ICA, using the same epoching and baseline parameters, was then applied to remove residual artifacts such as eye blinks. Finally, remaining artifactual epochs were discarded, previously removed channels were interpolated from neighboring electrodes, and the data were re-referenced to the common average.

Time-frequency measures were derived for each pulse train by computing ERSP and ITC across trials at every electrode over a −1000 to 1000 ms window, with the −800 to −100 ms interval serving as the ERSP baseline. ERSP and ITC time courses were then averaged within three frequency bands, alpha (7.5–13 Hz), beta (13–30 Hz) and gamma (30–75 Hz), and across the full band (7.5–75 Hz). Both measures were computed using a fast Fourier transform with a 64-ms Hanning taper, as implemented in EEGLAB.

The ERSP and ITC values were averaged within three regions of interest (ROIs): (1) a nine-electrode ROI over the ipsilateral (left) M1 containing electrodes C1, C3, C5, CP1, CP3, CP5, FC1, FC3, and FC5; (2) a nine-electrode ROI over the contralateral (right) M1 containing electrodes C2, C4, C6, CP2, CP4, CP6, FC2, FC4, and FC6; and (3) the midline Cz electrode.

For each participant and condition, the TEP of each ROI was computed as the mean across its electrodes (for Cz, the single-electrode signal was used). Prominent peaks of the grand-average TEP waveforms within the post-stimulus period (16–350 ms) were identified by visual inspection and are reported descriptively. Differences between stimulation sites were assessed statistically with point-by-point amplitude comparisons across the entire waveform for each ROI (see Statistical analysis).

GFP was calculated at each time point as the spatial standard deviation of the EEG signal across all 61 scalp electrodes, providing a reference-independent measure of the global strength of the scalp field.

### Statistical analysis

Differences in rMT across the three stimulation sites (face, hand, leg) were assessed in SPSS Statistics 23.0 (IBM Corporation, Somers, NY, USA) using a one-way repeated-measures analysis of variance (ANOVA), with the Greenhouse-Geisser correction applied when sphericity was violated (Mauchly’s test, *p* < 0.05). Significant effects were followed by paired-sample *t*-tests with Bonferroni correction for the three stimulation-site pairs (face vs. leg, face vs. hand, leg vs. hand).

Differences between stimulation sites in TEP, ERSP, ITC and GFP were assessed in MATLAB using point-by-point paired-sample *t*-tests at 1 ms resolution from 16 to 350 ms. At each time point, the same three stimulation-site pairs were compared directly; responses were not tested against baseline. The values compared were TEP amplitude (µV; epochs baseline-corrected from −1000 to 0 ms), ERSP (dB relative to the −800 to −100 ms baseline), ITC (unitless, 0 to 1), and GFP (µV). TEP, ERSP, and ITC were tested separately within each of the three ROIs, and GFP, being computed across all 61 electrodes, was tested once. Given the exploratory nature and large number of these comparisons, uncorrected *p*-values are reported. Significance was set at *p* < 0.05 throughout.

## Results

Of the 18 participants, TMS-EEG data were acquired for all 18 at the face target, 16 at the hand (two participants discontinued before the hand measurement due to fatigue), and 10 at the leg. For the remaining 8 participants, leg rMT exceeded 100% of maximum stimulator output (MSO), so the 90% rMT stimulation intensity could not be delivered. Thus, face analyses included 18 participants, hand 16, and leg 10. The stimulated locations, normalized on a Montreal Neurological Institute (MNI) brain, are shown in Fig. 2, which shows a clear somatotopy based on target areas, according to the motor homunculus.

**Fig. 1.**
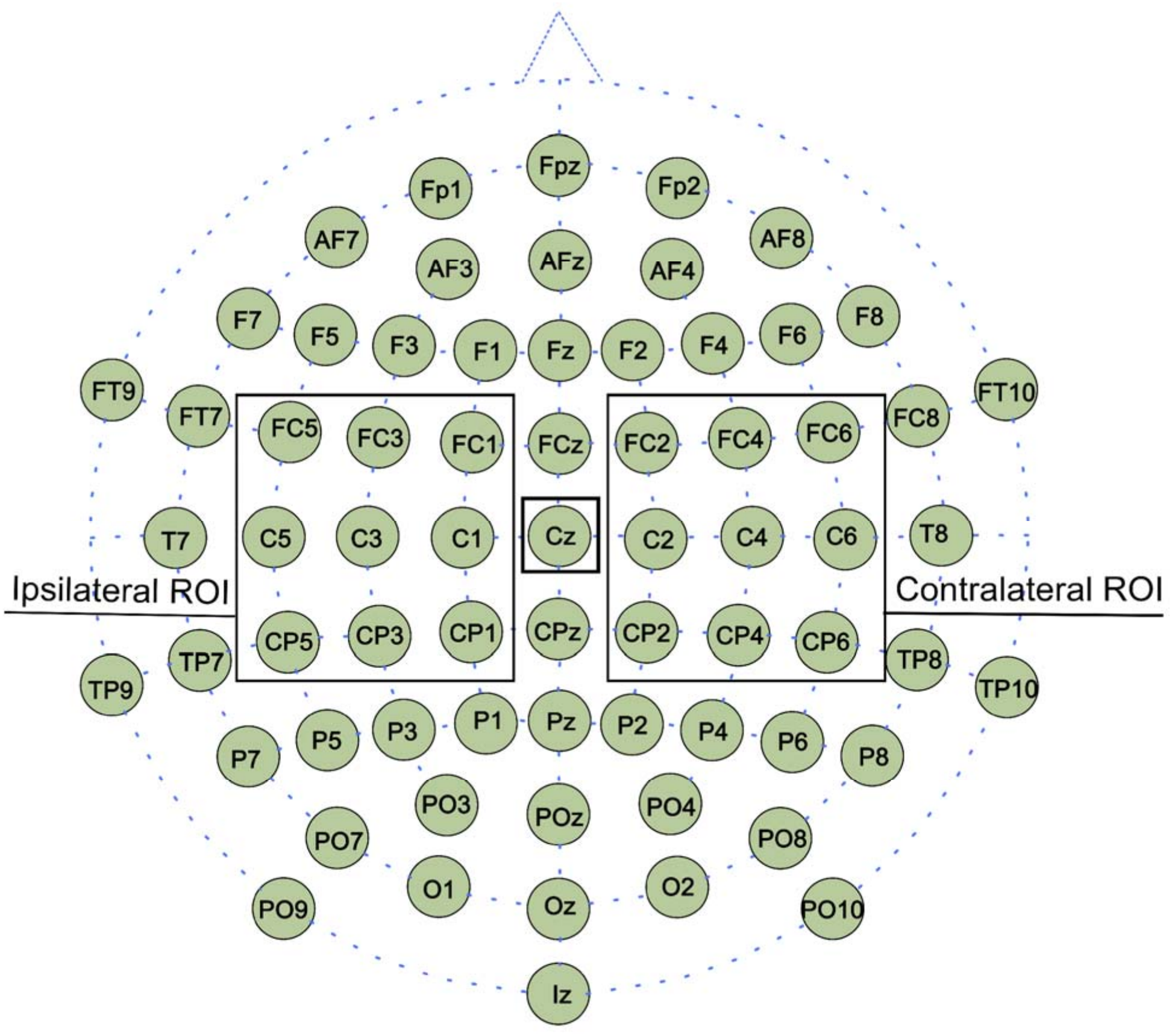
EEG electrode layout and regions of interest (ROIs). Boxes outline the ipsilateral (left) M1 ROI, the contralateral (right) M1 ROI, and the midline Cz electrode. Electrode positions are shown for the full 10–10 layout; 61 scalp electrodes were recorded (see Methods). The side, ipsilateral vs. contralateral, is with respect to the stimulated side

**Fig. 2.**
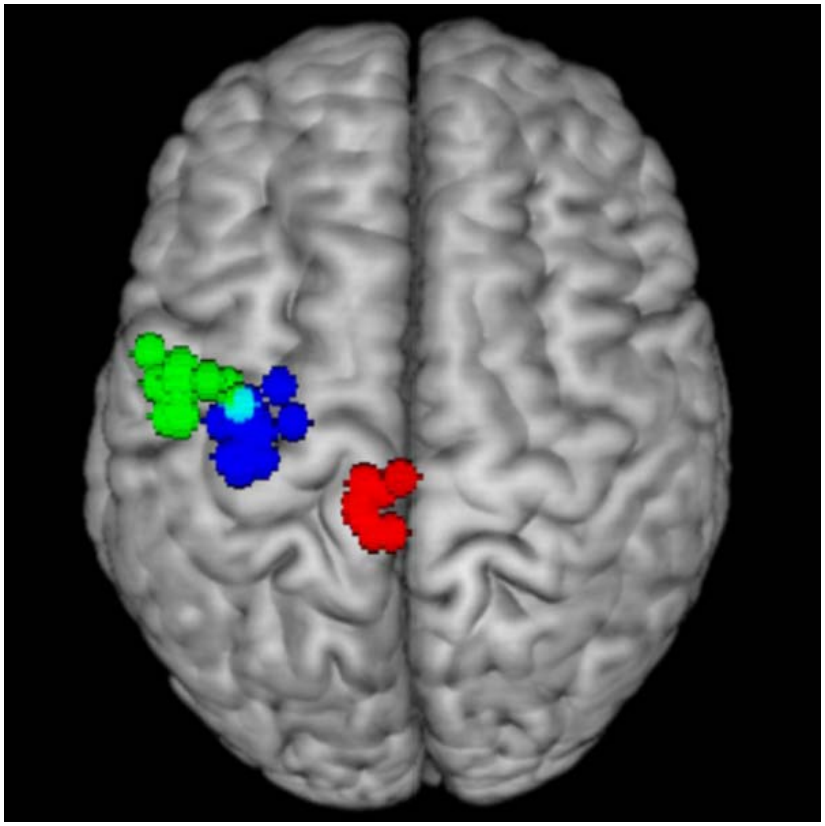
Stimulation sites of the three M1 targets for all participants, normalized to MNI space and displayed on a template brain (dorsal view). Red, leg; blue, hand; green, face

### Resting motor threshold

The rMT differed significantly across the three somatotopic regions (Fig. 3). The hand area exhibited the lowest rMT (44 ± 10% MSO), followed by the leg area (64 ± 18% MSO), while the face area required the highest stimulation intensity (67 ± 17% MSO); the leg values include only the 10 participants whose leg rMT was within the stimulator output. Pairwise comparisons revealed significant differences between hand and face (*p* < 0.001) and between hand and leg (*p* < 0.01), but no significant difference between face and leg.

**Fig. 3.**
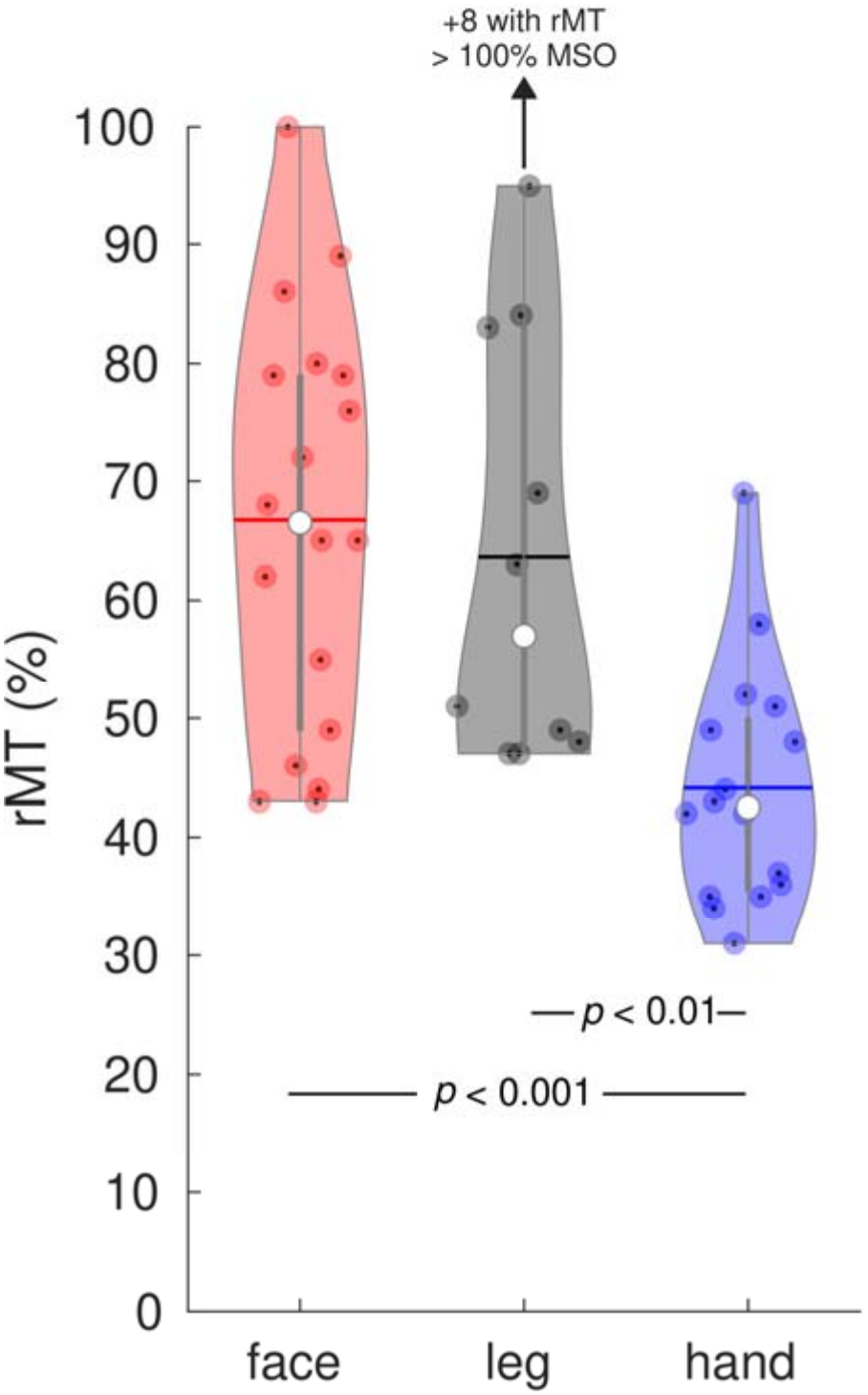
Resting motor threshold (rMT) of the three M1 representations. Violin plots with individual participants (dots) for face (red, n = 18), leg (black, n = 10) and hand (blue, n = 16); horizontal lines mark the mean and white circles the median. Leg values include only participants whose leg rMT was within the stimulator output. The arrow above leg marks the eight further participants whose leg rMT exceeded 100% MSO. Horizontal bars mark significant pairwise differences (face vs. hand, *p* < 0.001; leg vs. hand, *p* < 0.01). MSO, maximum stimulator output

### TMS-evoked potentials

TEP waveforms were analyzed in three ROIs: the ipsilateral ROI, the contralateral ROI, and the Cz electrode (Fig. 1).

#### Ipsilateral ROI

At the ipsilateral ROI, each stimulation site evoked a distinct TEP morphology (Fig. 4a). face stimulation produced an early biphasic deflection (N21, P35), followed by a prominent late negativity at N154 and a subsequent positive peak at P199. Leg stimulation evoked a markedly different waveform, comprising an early biphasic deflection (P31, N47, the latter corresponding to the N45), a series of low-amplitude mid-latency deflections (P82, N90, P107), and a later sequence of P138 and N169. hand stimulation produced peaks at P34, N84, P129, and N170, without a distinct negativity in the N45 window.

**Fig. 4.**
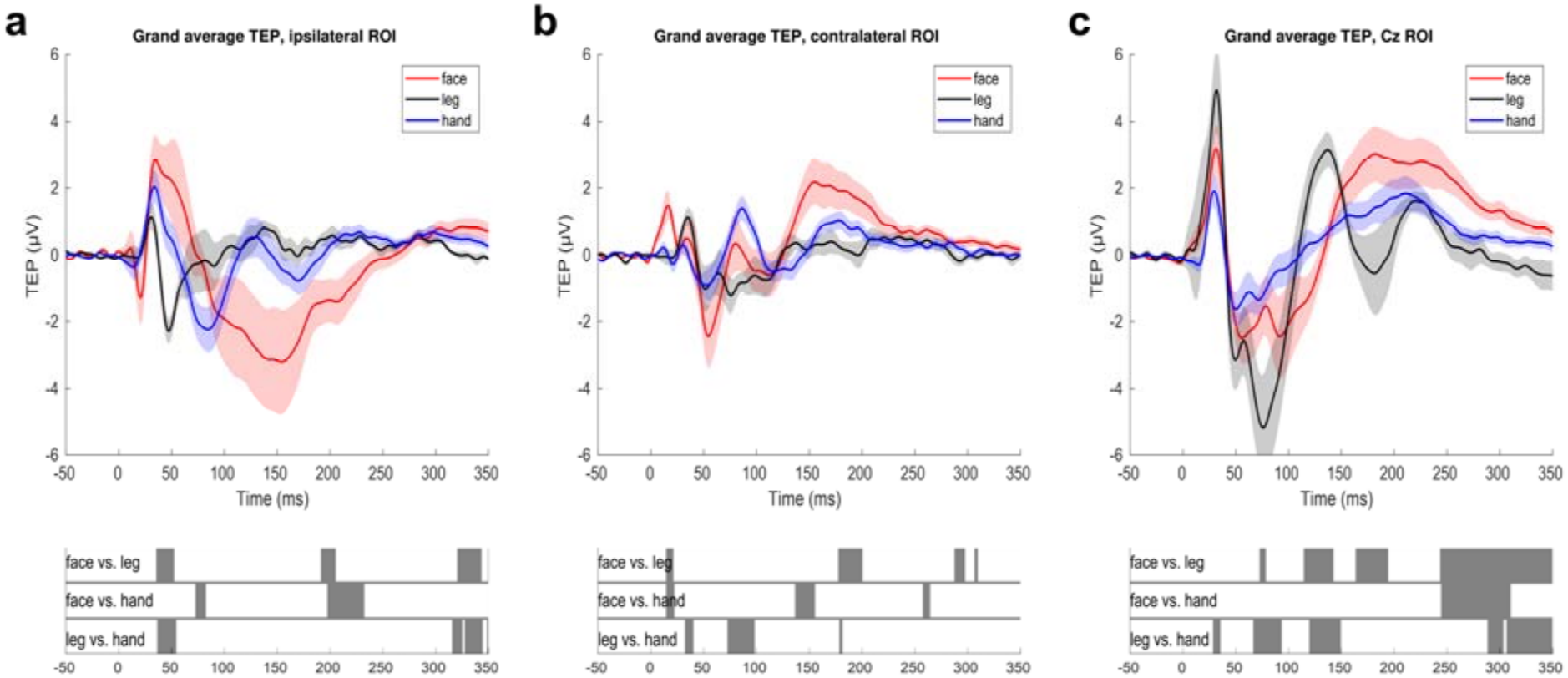
Grand-average TEPs at (a) the ipsilateral ROI, (b) the contralateral ROI, and (c) the Cz electrode after face (red), leg (black), and hand (blue) stimulation (90% rMT, left hemisphere; shaded areas, standard error of the mean (SEM)). Gray bars below each plot mark time points with significant differences between each pair of sites (face vs. leg, face vs. hand, leg vs. hand; point-by-point paired-sample t-tests, *p* < 0.05, uncorrected; 1-ms time windows from 16 to 350 ms)

Point-by-point paired-sample t-tests (*p* < 0.05, uncorrected) revealed several time windows of significant regional difference. Face and leg responses diverged early (36–52 ms) and in late windows (192–205 ms, 321–343 ms, and 350 ms). Face and hand responses differed at mid-latency (73–82 ms) and across an extended late window (198–232 ms). Leg and hand responses diverged early (37–54 ms) and in three late windows (316–325 ms, 328–344 ms, and 349–350 ms). Across the three comparisons, the earliest regional differences involved the leg representation: leg differed from both face and hand within an overlapping early window (∼36–54 ms) spanning the N45, whereas face and hand diverged only later (73–82 ms).

#### Contralateral ROI

At the contralateral (right) M1 ROI, each stimulation site again evoked a distinct TEP morphology (Fig. 4b). face stimulation produced an early positive deflection (P16) followed by an N27–P34 complex, a mid-latency sequence of N54, P80, and N112, and a late positivity at P155. Leg stimulation evoked the most complex waveform, comprising an early biphasic deflection (N19, P35), a series of mid-latency deflections (N51, P64, N76, P98), and a late sequence of P137, N147, and P171. hand stimulation produced an early N21 followed by P31, N53, P86, N117, and P178.

Face and leg responses diverged early (16–21 ms), in a late window (178–200 ms), and in two brief late windows (288–297 ms and 307–309 ms). Face and hand responses differed early (16–22 ms), at mid-latency (137–155 ms), and in a brief late window (258–264 ms). Leg and hand responses diverged early (33–40 ms), at mid-latency (73–98 ms), and in a brief window at 179–181 ms. Across the three comparisons, the earliest regional differences involved the face representation, which separated from both leg and hand within the first ∼16–22 ms, whereas leg and hand diverged only slightly later (33–40 ms).

#### Cz electrode

At the Cz electrode, all three stimulation sites shared a prominent early positive peak (∼P30–P32) but diverged thereafter (Fig. 4c). face stimulation produced this early positivity (P31) followed by an N56–P78–N92 sequence and a late positivity at P182. leg stimulation evoked the largest-amplitude waveform, comprising the early P32, a mid-latency sequence of N50, P57, and N76, and a late biphasic complex of P137 and N181. hand stimulation elicited an early P30, followed by an N50–P63–N72 sequence and a late positivity at P211.

Face and leg responses diverged at mid-latency (73–78 ms and 115–142 ms) and in two late windows (164–194 ms and 244–350 ms). Face and hand responses differed only in a single late window (245–310 ms). Leg and hand responses diverged earliest (29–35 ms), at mid-latency (67–93 ms and 120–149 ms), and in two late windows (289–303 ms and 307–350 ms). Across the three comparisons, the leg representation drove the earliest and most extensive divergence, as it did at the ipsilateral ROI, separating from hand within the first ∼35 ms, whereas face and hand responses remained statistically indistinguishable until ∼245 ms.

### Topographical differences

To examine the scalp distributions underlying the Cz TEP peaks, grand-average topographies were plotted for all three stimulation sites at the peak latencies of each site on a common color scale (Fig. 5). The peak latencies were derived from the face (Fig. 5a), leg (Fig. 5b), and hand (Fig. 5c) Cz waveforms; within each panel, all three stimulation sites are shown at the same set of latencies, allowing direct spatial comparison. The differences between stimulation sites described below were consistent across all three latency-sampling schemes, indicating that they did not depend on the particular peaks chosen for sampling.

**Fig. 5.**
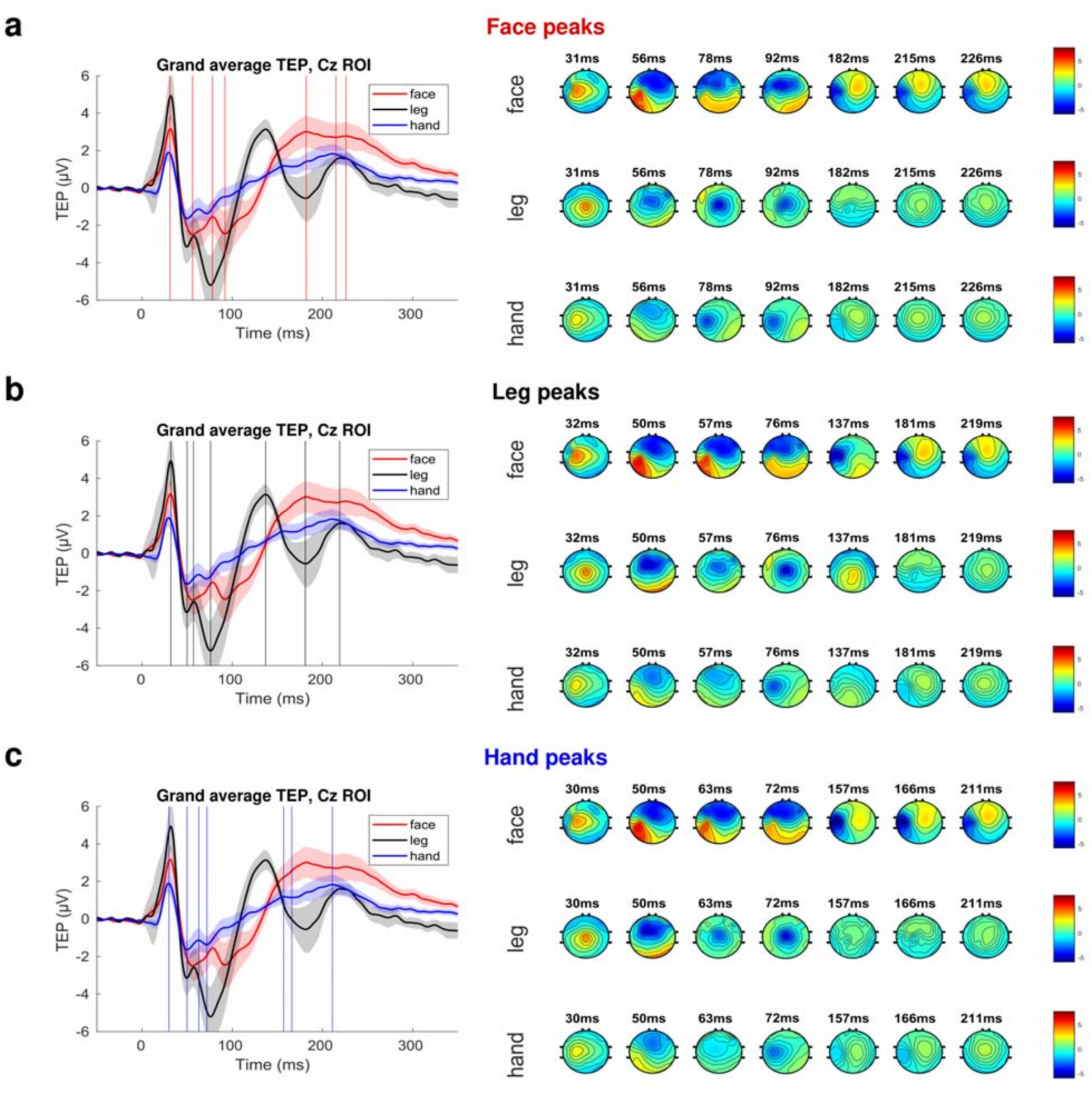
Scalp topographies at the Cz TEP peaks for each stimulation site. Each panel shows the grand-average TEP at Cz after face (red), leg (black) and hand (blue) stimulation (90% rMT, left hemisphere; shaded areas, SEM), with vertical lines marking the peak latencies of one site. Topographies to the right of each waveform show the scalp distribution for all three stimulation sites (rows: face, leg, hand) at those latencies. (a) Latencies of the face Cz peaks: 31, 56, 78, 92, 182, 215 and 226 ms. (b) Latencies of the leg Cz peaks: 32, 50, 57, 76, 137, 181 and 219 ms. (c) Latencies of the hand Cz peaks: 30, 50, 63, 72, 157, 166 and 211 ms. Color scale, −5 to +5 µV

At the earliest peak (approximately 30 ms), stimulation of all three sites evoked a central positivity maximal near the vertex. This response was most focal and highest in amplitude for leg stimulation, intermediate for face, where it was less sharply vertex-centered, with a more left-lateralized maximum, and lowest for hand, although only the difference between leg and hand was significant at Cz (29–35 ms; Fig. 4c). By the subsequent early peaks (approximately 50 to 78 ms), the central positivity reversed to a fronto-central negativity for all three sites. This negativity was most pronounced and spatially extensive for face stimulation, which also showed an opposing positivity over more posterior/inferior sites, which was weak or absent for leg and hand.

At mid-to-late latencies (approximately 130 ms onward), the leg and hand topographies became low in amplitude and spatially diffuse, approaching baseline, whereas face stimulation retained higher-amplitude, spatially structured topographies, including, from approximately 137 ms, a negativity over the left lateral scalp near the stimulation site together with a centro-frontal positivity that persisted to approximately 226 ms. Thus, although responses to all three sites shared a common early vertex-positive-to-negative sequence, face stimulation was distinguished by a less focal, more lateralized early distribution, a stronger and more widespread mid-latency negativity, and a sustained late response not seen for the limb representations.

### Global field power

GFP, reflecting overall cortical activation strength across all 61 scalp electrodes, differed substantially across stimulation sites (Fig. 6). Responses to all three stimulation sites showed a sharp rise from stimulus onset, but the magnitude and time course of the response varied markedly. face stimulation produced the largest GFP, peaking at approximately 5.5 µV near 55 ms and remaining elevated well into the late window. leg stimulation produced an intermediate response, peaking at approximately 4 µV near 50 ms before declining more steeply than face. hand stimulation produced the smallest and latest-peaking response, reaching approximately 2.5 µV near 85 ms.

**Fig. 6.**
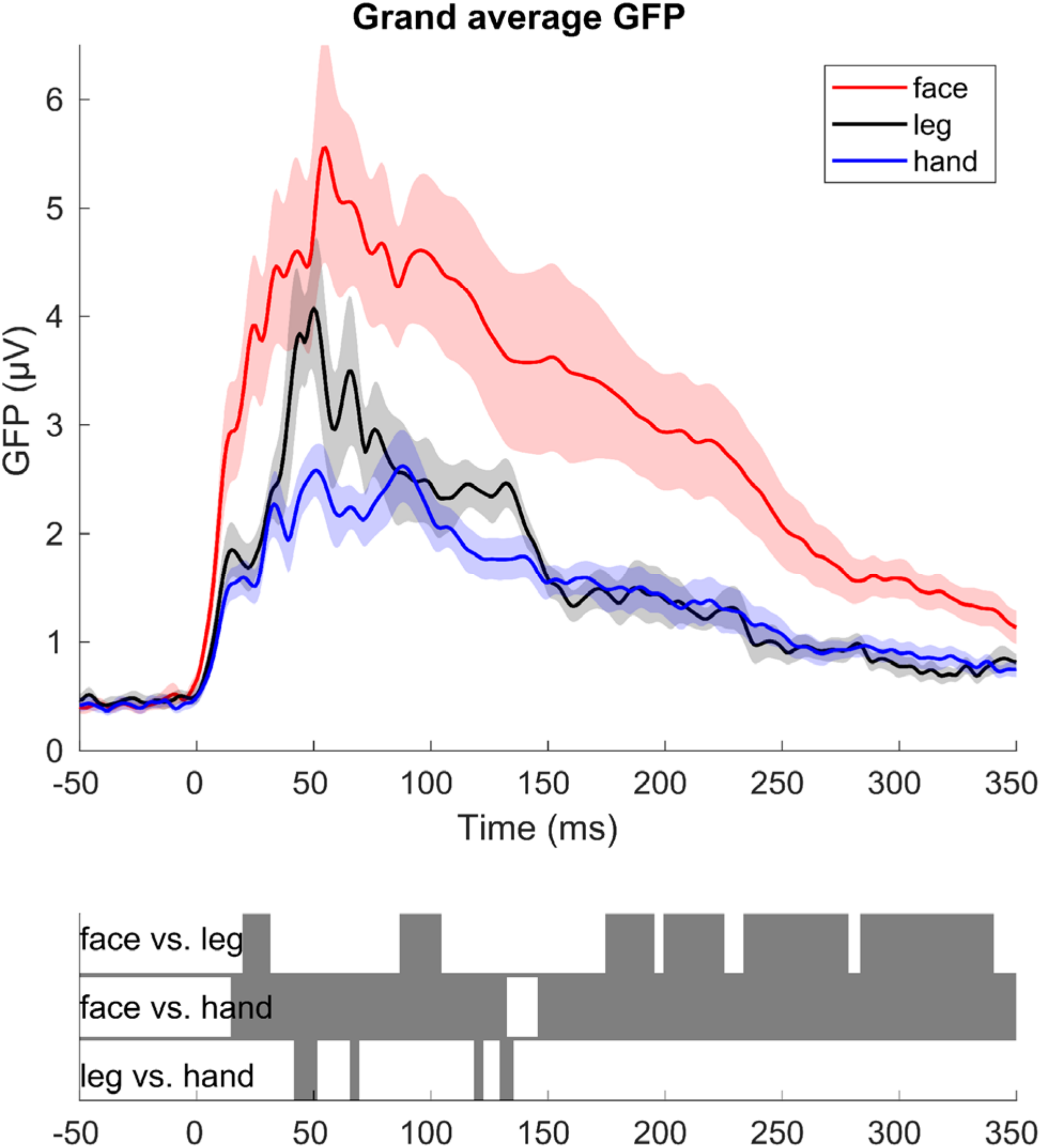
Global field power (GFP) after stimulation of the three M1 representations. Grand-average GFP across all 61 electrodes after face (red), leg (black), and hand (blue) stimulation (90% rMT, left hemisphere; shaded areas, SEM). Gray bars below mark time points with significant differences between each pair of sites (face vs. leg, face vs. hand, leg vs. hand; point-by-point paired-sample t-tests, *p* < 0.05, uncorrected)

Face and leg responses diverged early (20–31 ms) and across multiple mid-to-late windows (87–104 ms, 175–195 ms, 200–225 ms, 234–278 ms, and 284–340 ms). Face and hand responses showed the most extensive divergence, differing across nearly the entire post-stimulus period in two long windows (16–132 ms and 146–350 ms). Leg and hand responses diverged only in brief early-to-mid windows (42–51 ms, 66–69 ms, 119–122 ms, and 130–135 ms). The dominance of face-related differences is consistent with the elevated GFP for face stimulation.

### Event-related spectral perturbation

ERSP was analyzed in three frequency bands (mu/alpha, 7.5 to 13 Hz; beta, 13 to 30 Hz; and gamma, 30 to 75 Hz) and across the full band (7.5 to 75 Hz), with pairwise comparisons assessed by point-by-point paired-sample t-tests at 1 ms resolution (p < 0.05, uncorrected). Across all ROIs (Figs. 7 to 9, upper panels) and bands, regional differences were concentrated in the early post-stimulus period (roughly 16 to 100 ms), with the leg-related effects at Cz extending considerably later. Two features were consistent across frequency bands rather than specific to any single rhythm. First, each ROI was characterized by a single dominant contrast that recurred across all bands: face dominance in the ipsilateral ROI, a distinct, lower-amplitude hand response in the right M1 ROI, and leg dominance at Cz. Second, the spatial organization of these effects mirrored the stimulated representation. Consistent with the early clustering of significant windows, the difference between stimulation sites primarily reflected response magnitude and duration rather than peak timing.

**Fig. 7.**
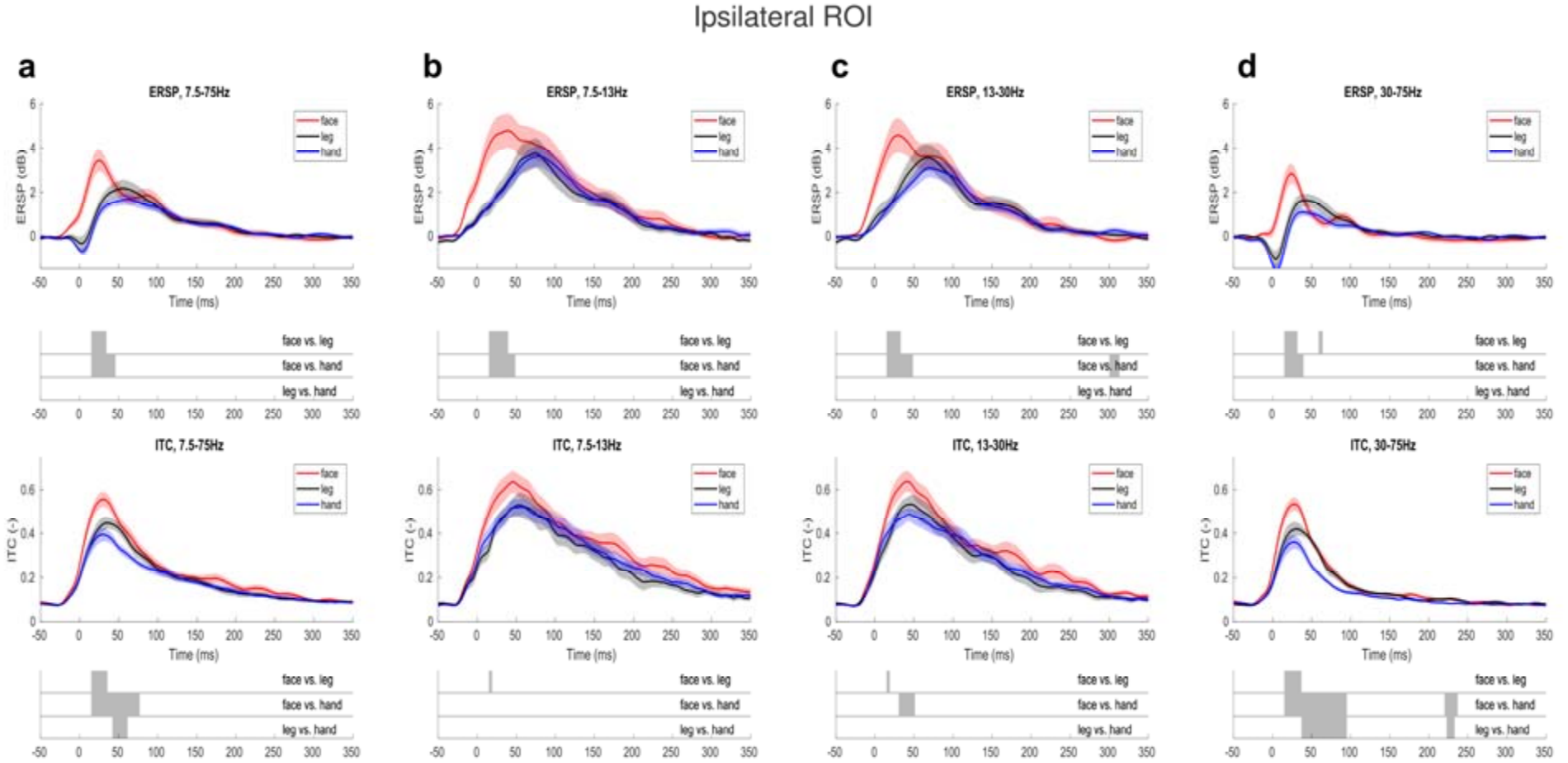
Event-related spectral perturbation (ERSP) and inter-trial coherence (ITC) at the ipsilateral ROI after face (red), leg (black) and hand (blue) stimulation (90% rMT, left hemisphere; shaded areas, SEM). (a) Full band, 7.5–75 Hz; (b) alpha, 7.5–13 Hz; (c) beta, 13–30 Hz; (d) gamma, 30–75 Hz. Upper rows, ERSP; lower rows, ITC. Gray bars below each plot mark time points with significant differences between each pair of sites (face vs. leg, face vs. hand, leg vs. hand; point-by-point paired-sample t-tests, *p* < 0.05, uncorrected). The 0–15 ms post-pulse interval was linearly interpolated before analysis (see Methods)

#### Ipsilateral ROI

In the ipsilateral ROI (Fig. 7, upper panel), face stimulation elicited a sharp, early response that dominated across all frequency bands, and this early dominance drove every significant separation. Face exceeded leg over an early window beginning at 16 ms in all bands (16 to 39 ms in alpha, 16 to 32 ms in beta, 16 to 31 ms in gamma, and 16 to 34 ms in the full band), with an additional brief gamma-band window at 60 to 63 ms. Face exceeded hand over a comparable but slightly longer early window (16 to 48 ms in alpha, 16 to 48 ms in beta, 16 to 39 ms in gamma, and 16 to 45 ms in the full band), with an additional late beta-band window at 301 to 313 ms. Leg and hand did not differ at any latency in any band. Notably, in the full and gamma bands, leg and hand showed a brief negative deflection before rising, whereas face lacked this early negativity.

#### Contralateral ROI

In the right M1 ROI (Fig. 8, upper panel), the hand response was distinct, showing the smallest early ERSP, whereas the face and leg responses were similar and did not differ significantly in any band. Face exceeded hand over an early window from 16 ms (16 to 43 ms in alpha, 16 to 32 ms in beta, 16 to 21 ms in gamma, and 16 to 26 ms in the full band). Leg exceeded hand over early-to-mid windows that extended later than the corresponding face-hand windows (29 to 50 and 65 to 76 ms in alpha, 20 to 87 ms in beta, 62 to 81 ms in gamma, and 16 to 41 and 58 to 89 ms in the full band), with an additional late gamma-band window at 249 to 258 ms.

**Fig. 8.**
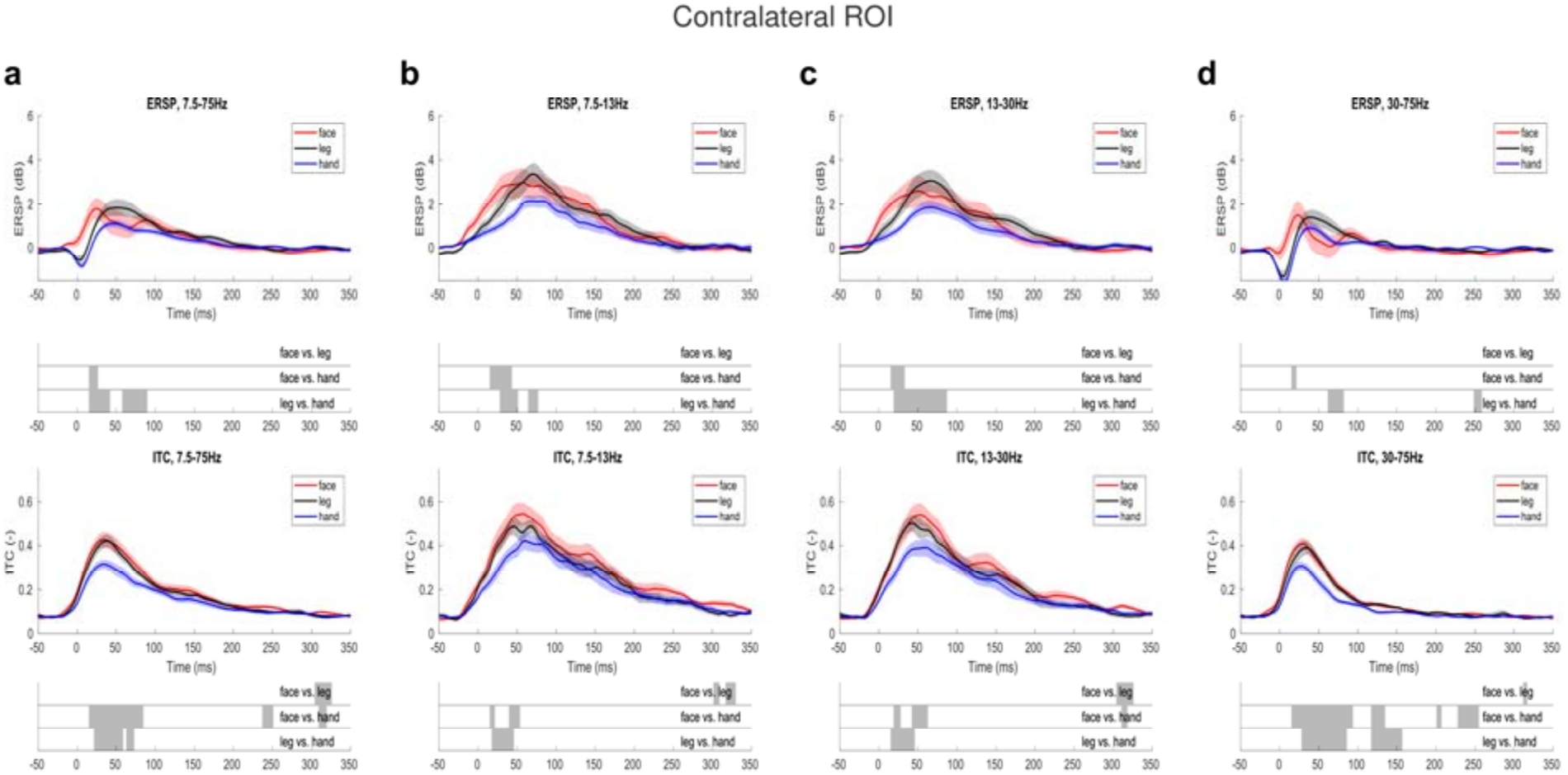
Event-related spectral perturbation (ERSP) and inter-trial coherence (ITC) at the contralateral ROI after face (red), leg (black) and hand (blue) stimulation (90% rMT, left hemisphere; shaded areas, SEM). (a) Full band, 7.5–75 Hz; (b) alpha, 7.5–13 Hz; (c) beta, 13–30 Hz; (d) gamma, 30–75 Hz. Upper rows, ERSP; lower rows, ITC. Gray bars below each plot mark time points with significant differences between each pair of sites (face vs. leg, face vs. hand, leg vs. hand; point-by-point paired-sample t-tests, *p* < 0.05, uncorrected). The 0–15 ms post-pulse interval was linearly interpolated before analysis (see Methods)

#### Cz electrode

At the Cz electrode (Fig. 9, upper panel), leg stimulation produced the largest and most sustained ERSP, and the leg-versus-hand contrast was by far the most extensive of the three comparisons. Leg exceeded hand over a near-continuous early-to-late window in the alpha (16 to 214 ms), beta (16 to 200 ms), and full (16 to 194 ms) bands, and over two windows in the gamma band (16 to 106 and 131 to 181 ms). Face and leg differed at mid-latency, with consistent windows across the beta (62 to 78, 91 to 123, and 158 to 187 ms), gamma (53 to 71 and 155 to 182 ms), and full (56 to 83, 89 to 118, and 154 to 186 ms) bands, and a single broader window in the alpha band (67 to 125 ms). Face and hand differed in a brief early window (16 to 32 ms in alpha, 16 to 27 ms in beta, 16 to 22 ms in gamma, and 16 to 27 ms in the full band) and again late (305 to 310 ms in alpha, 293 to 319 ms in beta, 256 to 263 and 315 to 319 ms in gamma, and 305 to 320 ms in the full band).

**Fig. 9.**
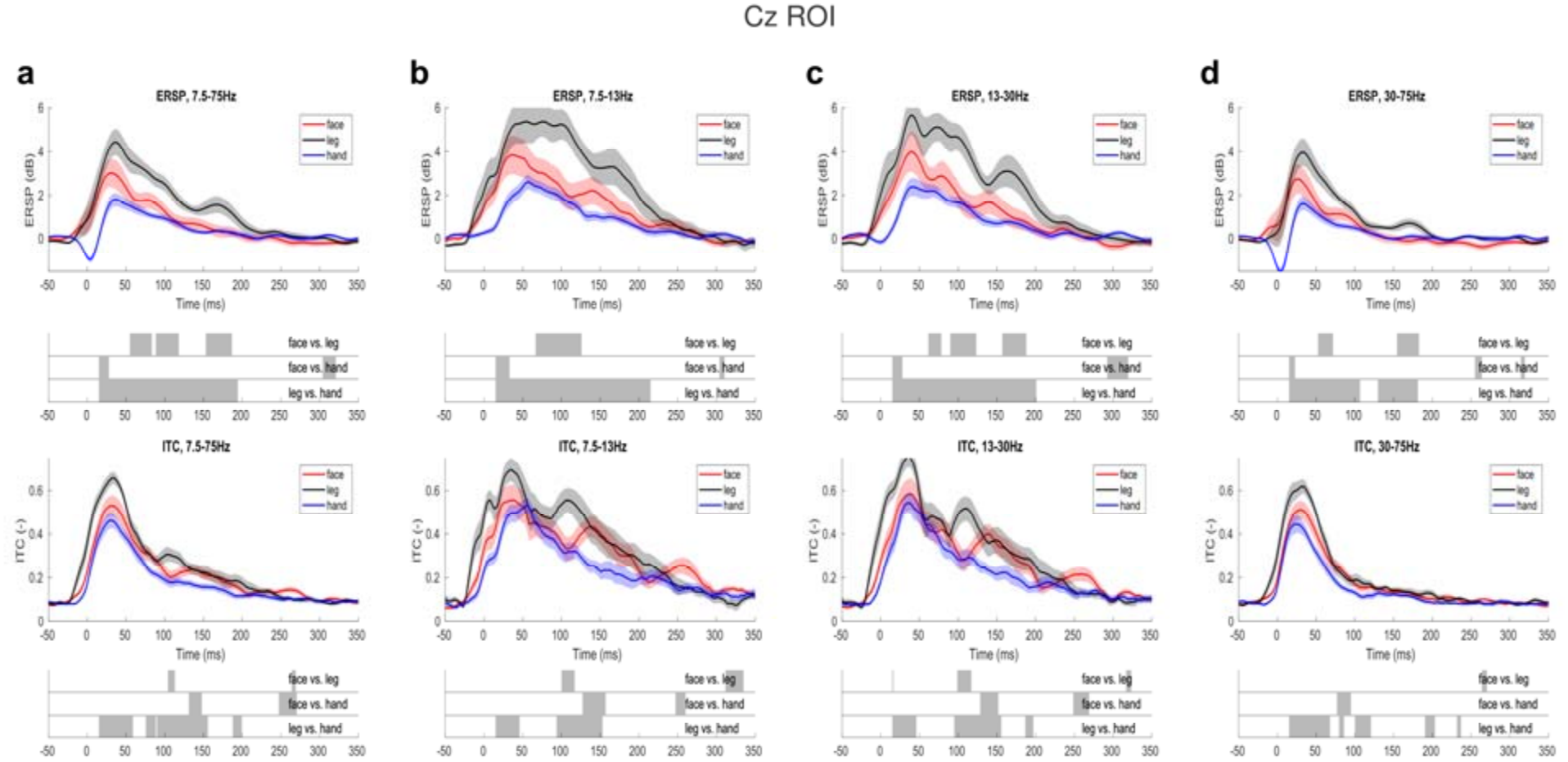
Event-related spectral perturbation (ERSP) and inter-trial coherence (ITC) at the Cz electrode after face (red), leg (black) and hand (blue) stimulation (90% rMT, left hemisphere; shaded areas, SEM). (a) Full band, 7.5–75 Hz; (b) alpha, 7.5–13 Hz; (c) beta, 13–30 Hz; (d) gamma, 30–75 Hz. Upper rows, ERSP; lower rows, ITC. Gray bars below each plot mark time points with significant differences between each pair of sites (face vs. leg, face vs. hand, leg vs. hand; point-by-point paired-sample t-tests, *p* < 0.05, uncorrected). The 0–15 ms post-pulse interval was linearly interpolated before analysis (see Methods)

### Inter-trial coherence

ITC was analyzed in the same three bands and the full band as the ERSP, with pairwise comparisons assessed by point-by-point paired-sample t-tests at 1 ms resolution (p < 0.05, uncorrected; Figs. 7 to 9, lower panels). Phase-locking peaked early across all stimulation sites and ROIs, within approximately 30-40 ms. As with the ERSP, each ROI was characterized by a single recurring contrast that matched the stimulated representation: a face advantage in the ipsilateral ROI, a distinct hand response in the right M1 ROI, and sustained leg dominance at Cz. The spatial concordance between the ITC and ERSP results indicates that the differences between stimulation sites were carried by phase-locked, evoked activity. The two metrics diverged in their frequency distributions; however, at the lateral M1 ROIs, the ITC differences were most pronounced in the gamma and full bands, whereas at Cz the leg effect was sustained across all bands.

#### Ipsilateral ROI

At the ipsilateral ROI (Fig. 7, lower panel), face stimulation produced the broadest early phase-locking, but the differences between stimulation sites were strongly frequency-dependent. In the alpha and beta bands, only brief separations appeared (face versus leg at 16 to 18 ms in both bands, and face versus hand at 31 to 50 ms in beta). In the gamma band, the differences were extensive: face exceeded leg from 16 to 36 ms, face exceeded hand from 16 to 94 ms, and leg exceeded hand from 38 to 94 ms, with matching late windows for the latter two comparisons at 221 to 236 and 223 to 233 ms, respectively. The full-band analysis captured the same pattern, with face differing from hand from 16 to 76 ms, from leg from 16 to 35 ms, and a leg-versus-hand window from 43 to 61 ms.

#### Contralateral ROI

At the right M1 ROI (Fig. 8, lower panel), hand again showed the lowest phase-locking, and both face and leg differed from it at early latencies, while face and leg differed from each other only late. Face exceeded hand in early windows that broadened at higher frequencies (16 to 21 and 40 to 53 ms in alpha; 20 to 27, 43 to 62, and 311 to 318 ms in beta; 16 to 93, 118 to 134, 202 to 207, and 229 to 254 ms in gamma; and 16 to 84, 238 to 251, and 310 to 319 ms in the full band). Leg exceeded hand over comparable early windows (18 to 45 ms in alpha, 16 to 45 ms in beta, 29 to 85 and 118 to 156 ms in gamma, and 22 to 58 and 63 to 72 ms in the full band). Face and leg differed only in the late post-stimulus period (302 to 309 and 318 to 329 ms in alpha, 305 to 325 ms in beta, 313 to 316 ms in gamma, and 305 to 325 ms in the full band).

#### Cz electrode

At the Cz electrode (Fig. 9, lower panel), leg stimulation produced sustained phase locking, and the leg-versus-hand contrast was again the most pronounced. Leg exceeded hand across repeated windows spanning the early-to-mid period in every band (16 to 45 and 94 to 152 ms in alpha; 16 to 45, 96 to 155, and 187 to 196 ms in beta; 16 to 67, 80 to 85, 101 to 120, 191 to 203, and 233 to 236 ms in gamma; and 16 to 58, 76 to 88, 91 to 155, and 189 to 199 ms in the full band). Face and hand differed mainly at mid-to-late latencies (128 to 156 and 248 to 260 ms in alpha, 129 to 151 and 249 to 269 ms in beta, 78 to 94 ms in gamma, and 132 to 147 and 248 to 270 ms in the full band). Face and leg differed in a smaller set of mid-latency and late windows (101 to 116 and 313 to 334 ms in alpha; an isolated point at 16 ms, 100 to 116 ms, and 318 to 323 ms in beta; 265 to 270 ms in gamma; and 105 to 112 and 265 to 269 ms in the full band).

### Mean ERSP/ITC time-frequency maps

Mean ERSP time-frequency maps (Fig. 10, left column) were dominated in all ROIs and stimulation sites by an early (approximately 0 to 150 ms), low-frequency (below approximately 30 Hz) power increase that decayed over time and frequency. The early broadband component extending transiently into the gamma range was, however, site-specific rather than universal: it was prominent for face stimulation but largely absent for leg and hand, which instead showed a brief early decrease in high-frequency (approximately 40 to 75 Hz) power immediately after the pulse, before the low-frequency increase developed. This pattern is the time-frequency correlate of the early negative deflection seen for leg and hand in the band-resolved full- and gamma-band ERSP; it coincides with the linearly interpolated 0–15 ms post-pulse interval, which the 64-ms analysis window extends to later time points. In the ipsilateral and contralateral ROIs (Fig. 10a and 10b), the face response showed the most prominent early broadband response, including a transient extension into higher frequencies, whereas the hand stimulation produced the smallest ERSP increase relative to the pre-stimulation baseline at both ROIs. At Cz (Fig. 10c), leg stimulation produced a substantially stronger and more sustained increase in low-frequency power, persisting to approximately 200 ms, than either face or hand stimulation, consistent with the extensive leg-versus-hand differences identified in the band-resolved analyses.

**Fig. 10.**
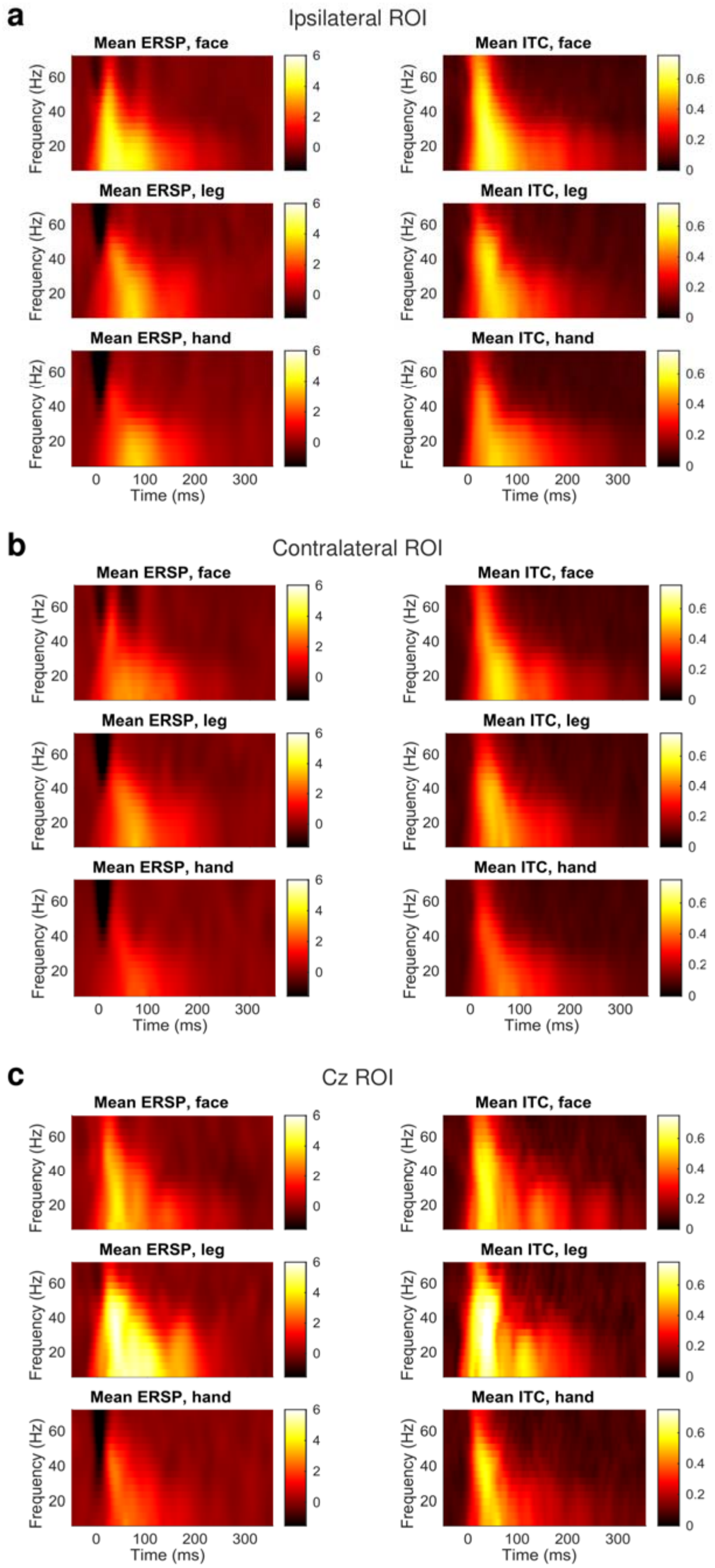
Grand-average time–frequency maps of ERSP (left column, dB) and ITC (right column) after face, leg and hand stimulation (rows) at (a) the ipsilateral ROI, (b) the contralateral ROI and (c) the Cz electrode

Mean ITC time-frequency maps (Fig. 10, right column) showed a similar spatial organization, with strong early phase-locking concentrated at low frequencies and decaying over time in all ROIs and stimulation sites. Consistent with the ERSP maps, face produced the broadest early phase-locking at the lateral M1 ROIs, extending transiently into higher frequencies, while hand was the weakest. At Cz, leg stimulation again produced the strongest and most sustained phase-locking, with a low-frequency component persisting well beyond that of face and hand. The close spatial correspondence between the ERSP and ITC maps indicates that the regional differences were carried by phase-locked, evoked activity.

## Discussion

In this TMS-EEG study, we compared the responses to stimulation of the face, hand and leg representations of the left M1 at corresponding 90% rMT. First, rMT differed across representations: it was lowest for the hand and higher for the leg and face, which did not differ from each other. In eight remaining participants, the leg rMT exceeded the maximum stimulator output. Second, the TEPs differed between representations in a site-specific manner. Face stimulation evoked an early bilateral complex, whereas hand and leg stimulation evoked early negativities only at the contralateral ROI. All three sites evoked a P30, which was larger after leg than after hand stimulation, and at the ipsilateral ROI only leg stimulation evoked a distinct N45. In the N100 window, the leg negativity was early and centered on the vertex, the hand negativity was centered over left centro-parietal electrodes, and the face negativity was broad and frontal before shifting to the left lateral scalp near the stimulation site. In the late window, face stimulation produced a dipolar topography, with a left lateral negativity and a centro-frontal positivity, whereas leg and hand topographies were weak and diffuse. Third, face stimulation evoked the largest and most sustained GFP. Fourth, the time–frequency responses followed the same site-specific organization: face responses dominated early at the ipsilateral ROI, the hand response was the smallest at the contralateral ROI, and leg responses dominated at Cz, where the leg-versus-hand difference was the most extensive and longest-lasting time–frequency effect. Together, these findings show that each representation produced a distinct response profile: face stimulation evoked the strongest, most widespread and most sustained response, including a late lateral component near the stimulation site; leg stimulation evoked earky, vertex centered responses, with larger P30, a distinct N45 and the strongest time-frequency response at Cz; and hand stimulation evoked the weakest time-frequency response at the M1 ROIs Because absolute stimulation intensity, sensory input, and cranial-muscle activation also differed between sites, particularly for the face, the following sections consider both cortical and non-cortical accounts of each difference.

### Face and leg regions require higher stimulation intensity than the hand to elicit motor responses

Both the leg and face representations required higher stimulation intensities than the hand representation, whereas the leg and face thresholds did not differ. Two biophysical factors can account for the higher leg threshold. First, the magnetic field generated by TMS decays rapidly with distance from the coil, and stimulation strength becomes negligible a few centimeters below the scalp (Ilmoniemi et al. 1999; Petersen et al. 2003), so deeper targets, such as the leg representation within the interhemispheric fissure (Davies 2020), require greater stimulation intensity (Groppa et al. 2012). Second, TMS activates horizontally oriented interneurons and afferent fibers more efficiently than perpendicularly oriented corticospinal output neurons, which contributes to lower thresholds in the hand area, where favorable fiber orientations are more common (Petersen et al. 2003). In addition, an EEG-based cortical excitability threshold also increases from the hand to the leg representation, but less steeply than rMT, suggesting that weaker corticospinal projections contribute to the higher leg threshold (Nazarova et al. 2026). A higher threshold for the face than for the hand representation is consistent with clinical observations that reliable facial MEPs can be difficult to obtain at rest (Groppa et al. 2012). Unlike the leg representation, however, the face representation is not deep; its location within cortical folds near the Sylvian fissure (Luppino and Rizzolatti 2000) may contribute, although the basis of its elevated threshold remains unresolved. Moreover, the leg values were obtained only from participants whose thresholds fell within the stimulator output range, so the mean leg rMT underestimates the leg threshold for the full sample. Finally, rMT and MEP amplitude remain stable across the day (ter Braack et al. 2019), so the regional differences are unlikely to reflect diurnal variation.

### TEP and topography responses

#### Face M1 stimulation evokes an early bilateral complex that may reflect cortical or peripheral activity

Face M1 stimulation evoked an early response complex not similar to hand or leg responses, containing an ipsilateral N21 and a contralateral N27. To our knowledge, this early bilateral complex has not been described before; the only previous TMS-EEG study of face examined interhemispheric signal propagation rather than individual TEP components (Ginatempo et al. 2025). Two interpretations are possible for this compound. On one hand, it may reflect cortical activity propagating between hemispheres. A transcallosal connection between the two face M1s has been demonstrated with TMS-EEG (Ginatempo et al. 2025). The 6 ms interval between the ipsilateral N21 and contralateral N27 is also consistent with the minimum interhemispheric conduction time of 5-6 ms reported for hand M1, although it has also been reported that true conduction times can be as long as 13ms (Ferbert et al. 1992). However, the contralateral ROI also showed a positive deflection at 16 ms (P16), preceding the ipsilateral N21. A contralateral response this early cannot be explained by transcallosal propagation from the ipsilateral N21; it falls at the first sample after the interpolated 0–15 ms interval and is more consistent with volume-conducted activity or a non-neural contribution. Moreover, early components within this latency range have been recovered following stimulation of lateral cortical sites after muscle artifact removal (Salo et al. 2020). More generally, although the origin of very early TEP components remains debated (Wang et al. 2026), several findings support an at least partly cortical origin: short-latency TEPs are modulated by conditioning of a connected cortical area (Veniero et al. 2013), their amplitude variability co-varies with MEP amplitude (Ferreri et al. 2011), and the N15 after M1 stimulation localizes to premotor and primary motor cortex in a dose-dependent manner (Van Hoornweder et al. 2026). On the other hand, the ipsilateral N21 and contralateral N27 may partly reflect cranial-muscle activation after lateral M1 stimulation (Mutanen et al. 2016); direct peripheral nerve activation has been reported during mapping of the facial motor representation (Säisänen et al. 2015), and differences in coil placement across stimulation targets can introduce site-specific muscle artifacts (Sulcova et al. 2022). Both peaks fall within the window in which muscle artifacts may not have fully recovered (Rogasch et al. 2013b). Distinguishing between these accounts would require examining whether the peaks are maximal over pericentral sensorimotor cortex, as expected for a cortical generator, rather than over lateral temporal electrodes, as expected for a muscle artifact (Christiansen et al. 2026), replicating the effect in source space (Ginatempo et al. 2025), or testing whether it survives coil tilting or rotation, which reduces muscle artifacts while preserving brain responses (Mutanen et al. 2013). Until then, face-specific TEP components within the first ∼40 ms should be interpreted with caution (Rogasch et al. 2013b).

#### All sites evoked a P30, which was larger after leg than after hand stimulation

The P30 is among the earliest consistently identified components of the M1 TEP, and topographic analyses indicate that it is specific to the stimulated region, with a generator close to the stimulation site; after sub-threshold stimulation its maximum lies near the vertex, shifted toward central electrodes of the stimulated hemisphere (Sulcova et al. 2022). Consistent with this, all three stimulation sites evoked an early positivity at Cz (P30–P32; Fig. 4c). Within this window, however, the only regional difference was between the leg and hand representations: the P30 was larger after leg than after hand stimulation at Cz (29–35 ms) and at the contralateral ROI (33–40 ms); the face P30 was intermediate in amplitude but did not differ significantly from either in the P30 window at any ROI (Fig. 4). A face–hand difference in the contralateral P30 could have been expected, because interhemispheric inhibition is present between the hand M1s but absent between the face M1s (Ginatempo et al. 2025). With a transcallosal conduction time of ∼5–13 ms (Ferbert et al. 1992; Ginatempo et al. 2025), a transcallosal volley would reach the contralateral hemisphere well before ∼30 ms. The absence of such a difference suggests that the interhemispheric inhibition difference between face and hand M1 is not expressed in the contralateral P30. The larger leg P30 at Cz is consistent with a local generator, as Cz lies closest to the leg stimulation site and the early TEP components evoked from leg, including the P30, show topographies consistent with generators in the medial sensorimotor cortex (Beck et al. 2026), and the leg P30 was also the most focal, centered on the vertex, whereas the face P30 was the broadest, with a left-lateralized maximum, and the hand P30 was weaker and also lay over left central electrodes (Fig. 5). leg also received a higher absolute intensity than the hand at 90% rMT, and TEP amplitude increases with stimulus intensity (Komssi et al. 2004). Intensity alone, however, does not explain the larger leg P30, because the face received a similar or higher absolute intensity without a P30 that differed significantly from that of the hand. The leg P30 persisted at the contralateral ROI but was smallest at the ipsilateral ROI. Because the leg representation lies on the mesial surface within the interhemispheric fissure (Davies 2020), leg-area generators on this surface can be oriented horizontally, producing scalp potentials that lateralize to the hemisphere opposite the generator; this “paradoxical lateralization” has been demonstrated for tibial-nerve somatosensory evoked potentials (Cruse et al. 1982; Lesser et al. 1987; Baumgärtner et al. 1998) and would favor the contralateral over the ipsilateral ROI. Finally, higher motor thresholds entail higher absolute stimulation intensity, which may increase sensory contamination of TEPs (Farzan and Bortoletto 2022), and the muscle and peripheral-nerve contributions discussed above for the early face complex can extend into the 25–40 ms window (Rogasch et al. 2013b). Conversely, TEPs in the 25–80 ms window have proved robust to auditory and somatosensory masking (Ross et al. 2022; Poorganji et al. 2023), and stimulator output has been linked to TEP amplitude only at late latencies (>170 ms; Niessen et al. 2021). A non-neural contribution to the P30, particularly after face stimulation, therefore cannot be excluded.

#### Stimulation of the leg area evoked a larger N45 at the ipsilateral ROI

At the ipsilateral ROI, the clearest regional difference in the early window involved the N45: leg responses differed from both face (36–52 ms) and hand (37–54 ms) responses (Fig. 4a). leg stimulation evoked a pronounced N45 (N47), whereas face and hand stimulation produced only small deflections in this window, without a distinct negative peak, before their later negativities at N154 and N84, respectively. The N45 is associated with fast inhibitory postsynaptic potentials mediated by GABA-A receptors, as GABA-A positive modulators increase its amplitude (Premoli et al. 2014), and is also shaped by NMDA receptor-mediated glutamatergic excitation, as an NMDA-receptor antagonist likewise increases it (Belardinelli et al. 2021), and it is typically centered over the stimulation site (Farzan and Bortoletto 2022). Stimulation intensity does not account for the larger N45 in the leg. All sites were stimulated at the same relative intensity (90% rMT), and although the amplitude of the TEP peak at ∼44 ms increases with stimulus intensity (Komssi et al. 2004), the face received a similar or higher absolute intensity than the leg, yet showed no distinct N45 at this ROI. No regional TEP differences were found around 60 ms (P60 window) at any ROI.

#### N100 topography differed across M1 representations: an earlier, vertex-centered negativity for the leg and a later, lateral negativity for the face

The N100 is the most pronounced and reproducible TEP component and has been associated with GABA-B-mediated slow inhibitory postsynaptic potentials (Nikulin et al. 2003; Premoli et al. 2014); following prefrontal stimulation, its amplitude also reflects the local balance of GABA and glutamate (Du et al. 2018). Whether the N100 indexes the stimulated region remains debated. TEPs change with the stimulation site (Lioumis et al. 2009; Casarotto et al. 2010), and after M1 stimulation the N100 is maximal at the stimulation site (Bonato et al. 2006), but N100s evoked from prefrontal, motor and auditory cortex, the vertex and the cerebellum all peaked at the vertex (Du et al. 2017), and the N100 converges between M1 and angular gyrus stimulation, consistent with a largely generic vertex potential (Sulcova et al. 2022). Within M1, our data show site-specific differences in this window. Between ∼70 and 95 ms, leg and hand responses differed at both Cz (67–93 ms) and the contralateral ROI (73–98 ms) (Fig. 4b, c). The topographies account for this pattern (Fig. 5): after leg stimulation, the negativity was focal and centered on the vertex (N76 at Cz), directly above the leg stimulation site, whereas after hand stimulation it lay over left centro-parietal electrodes, posterior to the hand stimulation site, so that Cz captured only part of it (N72) and the contralateral ROI recorded a positivity instead (P86). Face stimulation produced a broad frontal negativity over both hemispheres that was already present from ∼50 ms, together with a positivity over left posterior-lateral electrodes (Fig. 5a), and persisted to ∼92 ms (N92 at Cz). We propose that this bilateral frontal negativity reflects transcallosal propagation from face M1, as a transcallosal connection exists between the face M1s but, unlike that between the hand M1s, lacks interhemispheric inhibition (Ginatempo et al. 2025); this proposal remains untested here, because no face-specific difference was found at the contralateral ROI between 50 and 78 ms. At the ipsilateral ROI, the leg response showed no distinct N100, consistent with its negativity being centered at the vertex rather than over the lateral ROI, whereas the face negativity peaked later (N154), when the face topography showed a negativity over the left lateral scalp near the stimulation site, together with a centro-frontal positivity (Fig. 5a). Because the leg stimulation site lies beneath the vertex, the vertex-centered leg N100 cannot by itself distinguish a local from a generic source; after leg stimulation, the N100 shares the medial topography of the earlier components, whereas after hand stimulation only the N100 has a predominantly central distribution, which has been attributed to a residual sensory contribution (Beck et al. 2026). The hand and face negativities, however, were located away from the vertex, at the hand and face stimulation sites, respectively, indicating a site-specific contribution to the N100 window for these representations. The N100 is also susceptible to auditory and somatosensory contributions (Farzan and Bortoletto 2022), but absolute stimulation intensity, which differed across sites, has been linked to TEP amplitude only after 170 ms (Niessen et al. 2021), later than the differences reported here.

#### A late lateral negativity with a centro-frontal positivity persisted after face stimulation only

From ∼137 to ∼226 ms, face stimulation produced a dipolar topography, with a negativity over the left lateral scalp near the stimulation site and a positivity over centro-frontal electrodes, whereas leg and hand topographies were weak and diffuse in this window (Fig. 5). Face responses correspondingly differed from both leg (192–205 ms) and hand (198–232 ms) responses at the ipsilateral ROI, and at Cz from leg responses (164–194 ms) and, later, from both (Fig. 4). Late TEP components are commonly attributed to a generic vertex potential whose magnitude scales with the saliency of the stimulus regardless of modality (Mouraux and Iannetti 2009; Sulcova et al. 2022), and the sensory experience of TMS depends on the stimulation site (Ross et al. 2022; Biabani et al. 2024). Stimulation intensity alone does not account for the face pattern: absolute stimulation intensity predicts TEP amplitude in a similar window (174–241 ms; Niessen et al. 2021), yet the leg, which received a similar absolute intensity to the face (rMT 64 ± 18% vs. 67 ± 17% MSO), showed no comparable lateral late response. A site-dependent sensory contribution cannot be excluded, particularly for the face. However, a generic vertex potential would be expected to peak at the vertex (Du et al. 2017), whereas the face negativity lay near the face stimulation site, which indicates a site-specific contribution to this late response. Late TMS-evoked components (including P180 and N250) have been suggested to reflect activity within reverberating cortico-subcortical circuits, with recent evidence indicating contributions from thalamocortical dynamics and GABAergic inhibitory processes in both thalamic and cortical networks (Ferreri et al. 2011; Russo et al. 2025).

#### Face stimulation evoked the largest and most sustained GFP

GFP was largest after face stimulation, which differed from hand across almost the entire post-stimulus period (16–132 and 146–350 ms) and from leg early (20–31 ms) and throughout the late window (175–340 ms), whereas leg and hand differed only briefly (Fig. 6). Because GFP quantifies the strength of the scalp field across all electrodes, the face elevation summarizes the face-specific features described above: the early bilateral complex within the first ∼30 ms, the broad frontal negativity from ∼50 to ∼92 ms, and the late dipolar topography from ∼137 ms (Figs. 4 and 5). Stimulation intensity does not explain this ranking, as leg received a similar absolute intensity to face (rMT 64 ± 18% vs. 67 ± 17% MSO) yet produced a smaller GFP. Each face-specific window, however, carries its own caveat. The earliest face elevation overlaps the cranial-muscle artifact evoked by lateral M1 stimulation (Mutanen et al. 2016), which may not fully recover until 25–40 ms (Rogasch et al. 2013b), and after DLPFC stimulation, global field amplitude differed between masked and unmasked stimulation when measured over the whole response (25–275 ms) but not over the early window alone (25–80 ms) (Poorganji et al. 2023), indicating that the sensory contribution to the global response lies mainly after ∼80 ms. The sustained face GFP should therefore be read together with the component-level results rather than as an independent index of broader cortical engagement.

### General overview of TMS-evoked oscillations

TMS triggers complex EEG responses by engaging thalamocortical and corticocortical circuits, thereby generating region-specific oscillations. When different brain areas are stimulated, the resulting EEG shows strong activity at the natural frequency of the targeted site, with weaker oscillations around the natural frequencies of other, non-targeted regions (Paus et al. 2001; Rosanova et al. 2009). Each cortical area largely preserves its own natural frequency, both when it is engaged indirectly through its connections and when it is stimulated at different intensities, which suggests that the observed oscillations arise mainly from local physiological processes rather than widespread network effects (Rosanova et al. 2009). Distinct cortical areas therefore have area-specific oscillatory frequencies (Okazaki et al. 2021). Across the motor homunculus, the ERSP results describe a spatially organized response in which the recording site determined which stimulation condition dominated. Face dominated at the ipsilateral ROI; the hand response was the distinct, smallest one at the right M1 ROI; and leg dominated at Cz, where the leg-versus-hand difference was both the largest and the longest-lasting time–frequency effect (Figs. 7–9). This organization was preserved across the alpha, beta, and gamma bands, and the effects were concentrated early (within ∼100 ms) except for the sustained leg response at the vertex. The ITC results reproduced this spatial organization, and the agreement between the phase-locking and power measures indicates that phase-locked, evoked activity contributed substantially to the regional differences. This organization also matches the evoked potentials described above: the sustained low-frequency leg response at Cz coincides with the vertex-centered leg negativity (N76 at Cz; Fig. 5), and the early broadband face response at the ipsilateral ROI coincides with the early face complex and with the elevated face GFP (Figs. 4 and 6).

The frequency specificity of these effects should be interpreted with caution. With the 64-ms analysis window used here, each time point integrates activity over approximately ±32 ms, and the frequency resolution (∼16 Hz) is coarser than the alpha band itself. Alpha and beta estimates are therefore not independent, which partly accounts for the consistency of the regional effects across bands, and differences in peak timing shorter than ∼30 ms cannot be resolved.

### Frequency-specific findings

#### Alpha (mu) band (face larger at the ipsilateral ROI, leg sustained at Cz)

Face alpha ERSP exceeded leg (16–39 ms) and hand (16–48 ms) at the ipsilateral ROI, whereas at Cz leg exceeded hand almost continuously from 16 to 214 ms (Figs. 7 and 9). At M1, a sham procedure matching the auditory and somatosensory input of TMS induces a broadband increase in oscillatory power similar to that of real TMS (Gordon et al. 2021), so the alpha effects, particularly the sustained leg response at Cz, may include a sensory contribution.

#### Beta band (face larger at the ipsilateral ROI)

Face beta ERSP exceeded leg (16–32 ms) and hand (16–48 ms) at the ipsilateral ROI (Fig. 7). After subtraction of such a sham, a transient increase in beta-band power at the stimulation site remains specific to real TMS of M1 (Gordon et al. 2021). Given the frequency resolution of the present analysis, however, the beta effect cannot be separated from the alpha effect.

#### Gamma band (face larger at the ipsilateral ROI; early decrease for leg and hand)

Face gamma ERSP exceeded leg (16–31 ms) and hand (16–39 ms) at the ipsilateral ROI, and face gamma ITC exceeded hand from 16 to 94 ms (Fig. 7). Leg and hand showed a brief early decrease in gamma power that coincides with the interpolated 0–15 ms post-pulse interval and is therefore not interpreted as physiological. The early face gamma effect is also the one most exposed to cranial-muscle contribution: muscle artifacts evoked by stimulation of lateral cortical areas can be orders of magnitude larger than brain signals, last for tens of milliseconds and extend to higher frequencies than neural activity (Korhonen et al. 2011), particularly after lateral M1 stimulation (Mutanen et al. 2016). The early face gamma effect therefore cannot be separated from such a contribution in the present data.

Two further factors bear on the regional differences. First, TMS-induced ERSP increases with stimulation intensity (Saari et al. 2018). The leg dominance at Cz is consistent with the location of the leg stimulation site beneath the vertex, and the leg-versus-hand difference may partly reflect the higher absolute intensity delivered to leg than to hand; however, face and leg received similar absolute intensities (rMT 67 ± 17% vs. 64 ± 18% MSO), so intensity does not explain why face dominated at the ipsilateral ROI and leg at Cz. Second, the face effect at the ipsilateral ROI began at the first testable time point (16 ms), within the period of the cranial-muscle artifact evoked by lateral M1 stimulation (Mutanen et al. 2016), which may not fully recover until 25–40 ms (Rogasch et al. 2013b); after ICA removal of large muscle artifacts evoked by lateral stimulation, TMS-EEG data were free of artifacts only after ∼60 ms (Korhonen et al. 2011). Because the analysis window extends ∼32 ms around each time point, the earliest face ERSP and ITC effects cannot be separated from muscle or peripheral contributions in the present data.

## Limitations

This study has several limitations. First, evoking MEPs in leg muscles is more difficult than in hand muscles because of the deeper location of leg in the interhemispheric fissure, weaker monosynaptic corticospinal projections, a less favorable axon orientation for transsynaptic stimulation, and greater temporal dispersion over the longer central conduction distance (Groppa et al. 2012). Leg TEPs could not be recorded in eight participants whose leg rMT exceeded the maximum stimulator output. This exclusion biases the leg sample toward individuals with lower motor thresholds, so that the mean leg rMT underestimates the full-sample threshold and reduces statistical power for comparisons involving the leg. Second, the three targets differed in their peripheral side effects. TMS-related discomfort and muscle twitches are greatest over the inferior frontal and anterior temporal scalp sites and minimal along the superior midline (Meteyard and Holmes 2018), and stimulation of the face representation can co-activate facial and trigeminal-innervated muscles, as well as the facial nerve (Groppa et al. 2012). Face stimulation therefore carries the greatest risk of cranial-muscle artifacts, which are large, extend to high frequencies, and can persist for tens of milliseconds despite ICA-based cleaning (Korhonen et al. 2011; Rogasch et al. 2013b; Mutanen et al. 2016), whereas the leg target near the vertex lies over a region largely devoid of cranial musculature (Beck et al. 2026). Because stimulation intensity, discomfort, and peripheral co-activation differed across targets, the regional differences may partly reflect these non-cortical factors, and the early face effects, in particular, should be interpreted with caution. Third, regional differences were tested with point-by-point comparisons without correction for multiple comparisons, so isolated brief windows, particularly the late (>250 ms) differences, should be regarded as exploratory; effects that were sustained across many milliseconds and consistent across measures, such as the leg-versus-hand difference at Cz, are the most robust. Fourth, TEPs are largely stable across the day, but the N100 after left-hemisphere stimulation was larger in the afternoon than in the morning (ter Braack et al. 2019); because the order of the stimulation targets was randomized, such effects should be minimized at the group level. Fifth, the TMS-induced electric field is not confined to the targeted representation. In the motor homunculus, the hip representation lies adjacent to the leg representation (Roux et al. 2020), so the electric field induced over the leg may also have reached the hip representation, which is above the leg representation. Such co-activation need not be strong enough to evoke MEPs, but it could contribute to the EEG responses and cannot be excluded with the present design. Sixth, participants spanned a wide age range (23-72 years). In studies of the hand representation, older adults showed altered N45 amplitude, a smaller and later N100, a later P180, shifted N100 and P180 topographies, and a higher rMT (Opie et al. 2018; Bai et al. 2023); to our knowledge, age effects on TEPs from the face and leg representation have not been examined. Because all participants received stimulation at all three sites, age alone cannot explain between-site differences. However, because rMT increases with age, the eight participants whose leg rMT exceeded the stimulator output were older than the rest of the sample (mean age 57.8 vs. 37.5 years); five of them were aged 62 years and older, compared with one of the ten participants with leg data. Finally, TMS-EEG sessions are long because of the extended preparation time, and drowsiness and the transition to sleep markedly alter TMS-evoked EEG responses (Massimini et al. 2005), so changes in vigilance over the session may have contributed to individual responses.

## Conclusion

This study shows that TMS of the face, hand and leg representations of M1 evokes distinct EEG responses. Motor thresholds were lowest for the hand representation. The TEPs differed in a site-specific manner: face stimulation evoked an early bilateral complex and a late lateral response near the stimulation site; leg stimulation evoked a larger P30, a distinct N45 at the ipsilateral ROI and an early, vertex-centered negativity; and the hand negativity in the N100 window lay over left centro-parietal electrodes. Face stimulation also evoked the largest GFP, and the time–frequency responses reproduced this spatial organization, with face dominance at the ipsilateral ROI and a sustained leg-versus-hand difference at the vertex. These differences were not explained by stimulation intensity alone, but the early face effects in particular may include cranial-muscle and other peripheral contributions. Collectively, the findings indicate that TMS-evoked responses obtained from the hand representation cannot be generalized to other M1 representations, which should be considered when TMS is used to probe or modulate regions of the motor homunculus beyond the hand.

## Statements and Declarations

## Ethics approval

This study was performed in line with the principles of the Declaration of Helsinki. Approval was granted by the Kuopio University Ethical Board (protocol number 267/2017).

## Consent to participate

Written informed consent was obtained from all individual participants included in the study.

## Consent to publish

Not applicable.

## Data availability

The data can be made available on reasonable request from the corresponding author.

## Code availability

The code can be made available on reasonable request from the corresponding author.

## Author contributions

E.K., J.S., L.S., S.M., J.H., and N.N. designed the study. E.K., J.S., L.S., S.M., and J.H. collected the data. P.K. evaluated the MRIs. E.K. and J.S. analyzed the data. E.K., J.S., and N.N. prepared the figures. N.N. wrote the first draft of the manuscript. E.K. supervised the project and critically revised the manuscript. All authors reviewed the manuscript and approved the final version.

## Acknowledgments

The authors thank all participants for their time and cooperation in this study.

